# How phylogeny shapes what a DNA language model learns about coding sequence syntax in fungi

**DOI:** 10.64898/2026.12.23.776366

**Authors:** Hanna Glad, Alice Feurtey, Tobias Baril, Daniel Croll

**Affiliations:** Laboratory of Evolutionary Genetics, Institute of Biology, University of Neuchâtel, 2000 Neuchâtel, Switzerland; Department of Bioinformatics and Genetics, Swedish Museum of Natural History, Stockholm, Sweden; Science for Life Laboratory (SciLifeLab), Swedish Museum of Natural History, Stockholm, Sweden

## Abstract

DNA language models learn to predict nucleotides from surrounding context and can capture complex genomic features without prior annotation. However, it remains unclear how the evolutionary composition of training data shapes what these models learn and how well they generalize, especially to understudied lineages. Using fungi as a test case, we fine-tuned a compact DNA language model (GPN) on four datasets spanning phylogenetic scopes from a single class to the entire kingdom, and compared prediction confidence and embedding spaces across functional genomic regions in seen and unseen species. Phylogenetic scope had little effect on prediction confidence in most regions, but a pronounced effect at start codons and splice sites, where generalization depended critically on having closely related species in the training data. Notably, start codons of *Saccharomyces cerevisiae* were confidently predicted only by models trained with other Saccharomycotina genomes. In contrast, embedding spaces were similarly organized across models, suggesting that scope influences which lineage-specific features are captured rather than the nature of learned features. Generalization patterns thus provide insight into the conservation and divergence of syntactic features across fungi. Training data lacking a target lineage may bias variant effect predictions at functionally critical loci in non-model organisms.

## Introduction

Living organisms can be conceptualized as information processing systems. These systems are able to decode, act upon, and transmit information from one generation to the next. This information is encoded through nucleic acids (DNA, RNA), arranged into patterns that combine to form a complex genetic language underpinning the functional diversity across the tree of life. The properties of genetic sequences and the diversity of information they encode suggest a degree of consistency in the genetic language, akin to grammar in natural languages (Kari and Konstantinidis 2003; Eroglu 2015; Faltýnek et al. 2019; Akhmetov et al. 2025). Some grammar elements exhibit near-universality across the tree of life, such as the codon “ATG” that encodes methionine and signals the start of translation (Leder and Nirenberg 1964; Szathmáry et al. 2001; Lobanov et al. 2010). However, while such common signals exist, several major lineages of the tree of life have adopted specific language elements, contributing to diversification and adaptation among species. For example, alternative start codons are known to exist, most notably in bacteria, where tRNAs can recognize “GTG” or “TTG” sequences as encoding a methionine initiation site (Lobanov et al. 2010). Early molecular biology focused on protein-coding information, and the genetic language was long conceptualized as largely equivalent to the genetic code (i.e., which codon encodes which amino acid) (Crick 1970). However, the discovery of functional non-coding RNAs (Wassarman and Storz 2000) and structural elements such as telomeres has led to a broader understanding of how biological functions are encoded by nucleic acid sequences. Additionally, recent discoveries have pointed to the importance of sequence context surrounding particular genetic elements, which we will refer to as “syntactic features”. For example, the Kozak consensus sequence is a short untranslated sequence surrounding an ATG codon in eukaryotes that promotes recognition of the corresponding AUG as a translation-initiation site rather than a methionine to be incorporated in a protein sequence (Kozak 1984; Kozak 1990). As with alternative start codons, variations of the exact sequence are known to exist between lineages, and mutations in this contextual pattern are known to impact levels of gene expression (Li et al. 2017). While there is increasing recognition that syntactic features in genetic sequences are important determinants of biological function, many remain poorly characterized.

In coding regions, the impact of particular genetic variants can be estimated using the constraints of protein sequence translation; i.e., whether or not the alternative nucleotide changes the resulting protein sequence, and the likelihood of the protein’s function being fundamentally altered by said change. In non-coding regions, no such constraints facilitate the estimation of the functional impact of a given variant. The combination of key advances in natural language processing (NLP), deep learning approaches and the broad availability of high-quality genomic datasets opens up new avenues for investigating syntactic patterns in genomic sequences. DNA language models are trained on large collections of sequences, most typically through a masked language modeling objective (MLM), which consists of masking (or “hiding”) a number of individual positions in each input sequence and training the model to “fill in the blanks” using the remaining sequence context. Essentially, the model maps input sequences to an internal numerical representation, called the embedding space, that it then decodes into predictions about the missing nucleotides’ identities. In other words, the model learns to structure its embedding space according to features that maximize its ability to make correct predictions across all input sequences simultaneously. Given that such DNA language models do not require any prior functional annotation of the input sequences in order to train, these models are particularly well-suited candidates for capturing syntactic features in genomic sequences. Consequently, DNA language models show striking performance in applications for variant effect prediction (VEP) of mutations discovered within a species in both coding and non-coding regions (Paul et al. 2014; Benegas et al. 2023; Benegas et al. 2025).

To provide an estimate of functional impact, VEP tools derived from DNA language models typically compare model outputs between variants observed against a reference background. The rationale is that, provided the model has learned biologically relevant features, high probabilities should be assigned to nucleotide identities at positions where these identities have the largest biological impact. For example, a low output probability for an observed allele relative to a high output probability for the reference allele suggests that the observed variant deviates substantially from the model’s expectation. Because the model learns which nucleotides are expected in a given sequence context from the genomes it was trained on, a low probability indicates that the observed allele rarely occurs in similar contexts. Assuming that this rarity reflects selective constraint on the site, the alternative allele is then considered more likely to have a functional impact than a variant whose output probability is similar to that of the reference. While large-scale foundation models such as DNABERT-2 (Zhou et al. 2023) or Nucleotide Transformer (Dalla-Torre et al. 2025) currently offer the best performance on VEP in non-coding regions (Shu et al. 2026), compact models with simpler architectures also perform well on VEP tasks. For example, the Genomic Pre-trained Network (GPN) is a DNA language model made up of only 25 convolutional blocks. Unlike most foundation models, GPN has no attention mechanism, the component of transformer architectures that weighs information from all positions of the input sequence and whose computational cost grows quadratically with sequence length. Despite this simplicity, GPN can outperform traditional supervised methods for VEP in the model plant *Arabidopsis thaliana* (Benegas et al. 2023). Smaller models not only require fewer resources to train, but may be easier to interpret compared to larger models, due mostly to the reduced number of parameters. Because it is compact, can be fine-tuned on modest hardware and requires no functional annotation, GPN is well suited to systematically comparing models trained on different datasets, as we do here.

Despite the promise of DNA language models for VEP, the influence of training data structure on model performance and generalizability remains poorly understood. To ensure generalizability, an increasing number of foundation models are designed as multi-species models to expose models to as much sequence diversity as possible. A study of deep-learning models that predict mRNA abundance from DNA sequence showed that these models generalize well across species (Wrightsman et al. 2024). Varying the number of species in the training data further showed that more diverse training data leads to better performance, based on auROC and correlation coefficients between observed and predicted values across multiple individual training runs (Wrightsman et al. 2024). However, the study focused only on species of Andropogoneae, a grass tribe that includes maize and sorghum and whose members diverged only about 17.5 million years ago. Whether this relationship between training data diversity and model generalizability holds at much deeper phylogenetic distances, spanning hundreds of millions of years of divergence, remains an open question. Fungal DNA language models provide first indications that the composition of the training data matters. Species-aware models trained on 1,500 genomes from more than 800 fungal species recovered regulatory motifs in the held-out genus *Saccharomyces* and reproduced the distinct positioning of transcription initiation signals in *S. cerevisiae* compared with *S. pombe* (Karollus et al. 2024). More directly, a masked language model pretrained on fungal genome sets of increasing breadth, ranging from a single *S. cerevisiae* genome to 1,341 genomes spanning the kingdom, reached its lowest validation loss at the order level rather than at the kingdom level (Chao et al. 2025). In both studies, however, quantitative evaluation was restricted to *S. cerevisiae*, leaving open how phylogenetic scope affects generalization across an entire kingdom and whether its effects differ between functional regions.

Fungi offer a well-suited system to address these questions. The kingdom is estimated to comprise between 2.2 and 3.8 million species (Hawksworth and Lücking 2017), shows high genomic and phenotypic complexity and spans deep evolutionary divergences, such as that between its two major phyla, Ascomycota and Basidiomycota. At the same time, most fungi have compact genomes, and high-quality assemblies and gene annotations are available for a large and rapidly growing number of species, notably through JGI MycoCosm (Grigoriev et al. 2014). This makes it possible to assemble training datasets of controlled phylogenetic composition at several hierarchical levels, from a single class to the entire kingdom. Fungal lineages are also known to differ in syntactic features of their genomes. For example, intron density and the sequences surrounding splice sites vary considerably between fungal species (Kupfer et al. 2004), and budding yeasts such as *Saccharomyces cerevisiae* use a distinct mechanism to select transcription start sites (Hahn and Young 2011; Lu and Lin 2021). Fungi therefore combine the phylogenetic breadth and the known variation in genomic syntax needed to evaluate how the phylogenetic scope of training data shapes what DNA language models learn.

Here, we address key open questions about the influence of the phylogenetic scope of training data on the learning of syntactic features and whether phylogenetic effects are similar across different types of functional regions. Specifically, we ask (i) whether widening the phylogenetic scope of the training data changes what a DNA language model learns, (ii) how well the learned features generalize to species not seen during training, depending on their phylogenetic distance to the training species, and (iii) whether these effects differ between functional regions such as coding sequences, start codons and splice sites. To address these questions, we fine-tuned four instances of GPN on fungal datasets of increasing phylogenetic scope, from a single class (Dothideomycetes) to a subphylum (Pezizomycotina), a phylum (Ascomycota) and the entire kingdom. We then compared prediction confidence and embedding spaces across functional regions, both in species seen during training and in held-out species at a range of phylogenetic distances from the training data. We found that phylogenetic scope had little effect on prediction confidence in most genomic regions, but strongly affected start codons and splice sites in specific lineages, most notably start codons of *S. cerevisiae*, which were confidently predicted only by model instances trained with genomes of other budding yeasts (Saccharomycotina). In contrast, the overall organization of the embedding spaces was similar across model instances.

## Methods

We used an existing model (GPN) based on a convolutional neural network (CNN) architecture that was designed for VEP in *A. thaliana* (Benegas et al. 2023). GPN was trained with an MLM objective, using single nucleotides (i.e., A, T, C or G) as individual tokens and a context size of 512, with 15% of tokens masked randomly. After training on 8 genomes from the Brassicales order, the authors of GPN demonstrate that a log ratio between the model’s output probabilities for reference (*p(REF)*) and alternate alleles (*p(ALT)*), referred to as the “GPN score”, consistently reflects predicted variant effect scores from more traditional methods (Benegas et al. 2023).

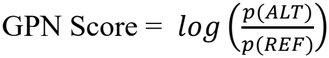

GPN is a small language model, and can be trained on consumer-grade hardware (NVIDIA RTX 3090 with 24 GB VRAM). Nevertheless, despite receiving no additional information about inputs other than sequence tokens, GPN’s embedding space distinctly clusters sequences by their general function (i.e., coding, intronic or intergenic). This echoes observations about the structure of embedding spaces of larger, more complex models such as DNABERT-2 (Zhou et al. 2023) or Nucleotide Transformer (Dalla-Torre et al. 2025). Given these properties, we chose to use GPN as a base model for our investigations.

When trained on a small phylogenetic range, GPN’s embeddings are linearly separable between functional classes, indicating that sequence function is a primary organizing principle in the model’s embedding space. However, this was demonstrated only within a narrow phylogenetic range (Benegas et al. 2023). In order to gain insight into how well function-encoding representations generalize across broader ranges, and how the phylogenetic diversity of the training data influences what syntactic features are learned, we created four individual datasets organized by hierarchical phylogenetic level. The first set consisted of 41 fungal genomes belonging to both the Ascomycota and Basidiomycota phyla; the second of 40 genomes from the Ascomycota phylum only; the third of 26 genomes from the Pezizomycotina subphylum; and the last of 25 genomes from the Dothideomycetes class [Figure 1]. Sampling was done by selecting genomes with high assembly quality and with a publicly available gene prediction. We also attempted to cover the phylogenetic diversity within each of the phylogenetic levels selected, limiting overrepresentation of specific phylogenetic groups as much as availability of data allowed. The Fungi, Ascomycota and Pezizomycotina datasets thus included genomes from 12, 7 and 4 classes, respectively [Supplementary table 1]. Owing to data availability, Saccharomycotina remained strongly represented in the Ascomycota and Fungi datasets (25 and 21 genomes, respectively).

**Figure 1:**
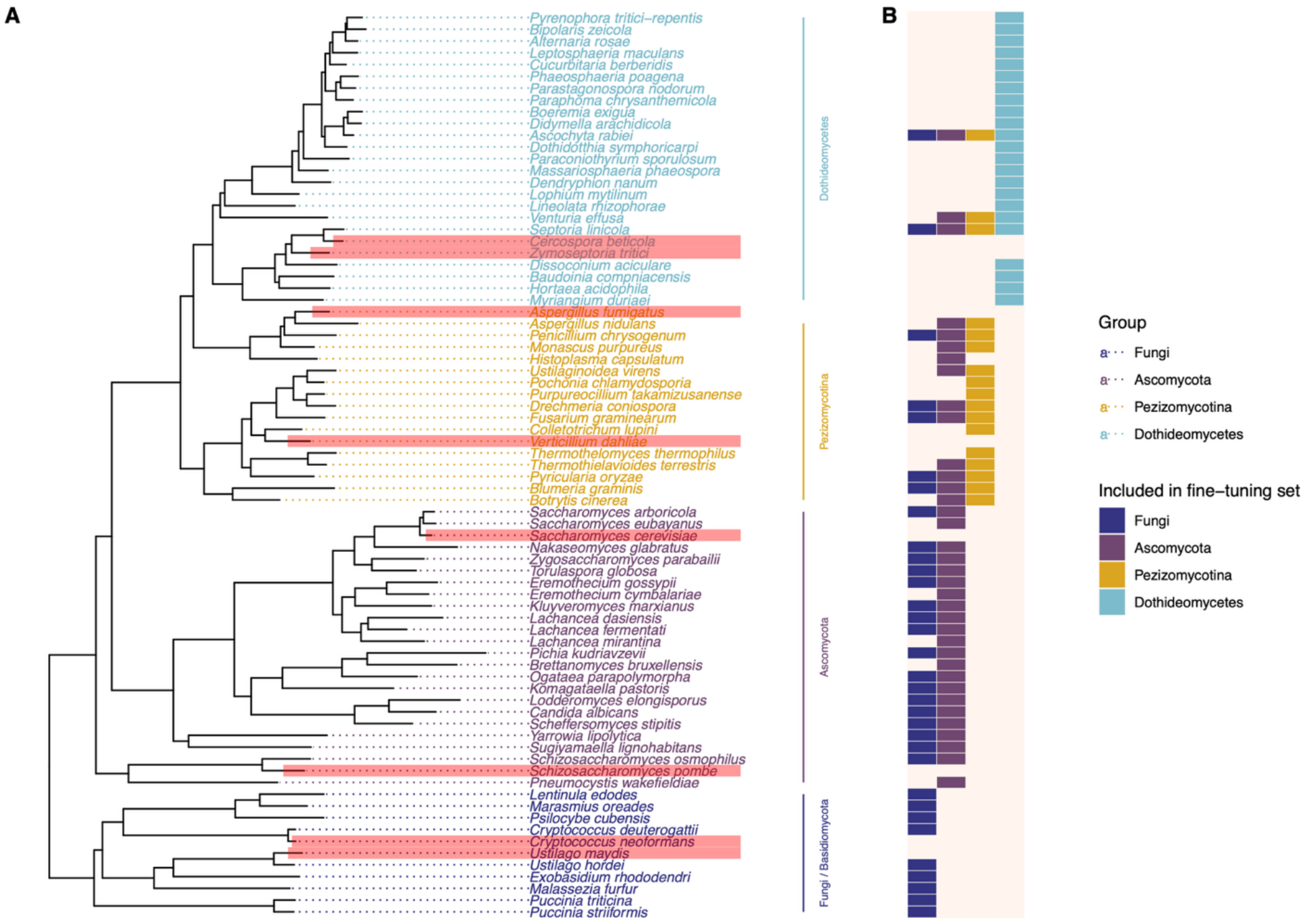
A) Phylogenetic tree of the 79 included species that are represented in the supermatrix phylogeny, inferred with IQ-TREE2 from a concatenated alignment of conserved BUSCO orthologs (see Methods), showing their distribution into the four datasets used for model fine-tuning. Species names and the bars to the right of the tree are colored by the narrowest of the four phylogenetic groups to which each species belongs (Fungi, here the Basidiomycota; Ascomycota; Pezizomycotina; Dothideomycetes). The eight test species, unseen by all model instances, are highlighted in red. B) Presence (filled cells) or absence of each species in the four fine-tuning sets (Fungi, Ascomycota, Pezizomycotina and Dothideomycetes).

We then followed the authors’ suggested training scheme to fine-tune GPN on each dataset, resulting in four individual model versions (Benegas et al. 2023). For each fine-tuned model, chromosomes from the training species were reserved specifically for the model validation set. We then compared the performance of each fine-tuned model on a common test set, which consisted of whole genomes from two species from each of the four phylogenetic levels used in our training sets, all held out from training for every model instance (eight test species in total) [Figure 1].

To create the training datasets, all included assemblies were cut into overlapping intervals of 512 base pairs using a stride of 256. Chromosomes or scaffolds were assigned to the training set, training-time validation set, and per-instance validation set with initial probabilities of 95%, 2.5%, and 2.5%, respectively, excluding chromosomes reserved for validation. Each assembly was then subsampled to contribute a maximum of 250,000 training sequences and 15,000 sequences to each validation set. All data in both validation sets originated from chromosomes that were blacklisted from training. Input sequences for the independent test set and the per-instance validation sets were created by extracting windows of 512 base pairs centered on a nucleotide with a specific function of interest according to the annotation (start codon, stop codon, coding, intergenic, intronic, UTR3, UTR5, acceptor splice site, or donor splice site) [Supplementary table 1]. UTR annotations were available for only four of the eight test species (*Cercospora beticola*, *Schizosaccharomyces pombe*, *Verticillium dahliae* and *Zymoseptoria tritici*). This was done so that the models could use the maximum amount of contextual information in both directions to make a prediction at a position of interest. For example, any nucleotide within an ATG start codon was labeled with the “start codon” function, but only the position the model was asked to predict was masked during inference. The test and validation sets used for analysis were sampled to contain a balanced number of positions for each function: approximately 600 per functional category and species in the test set, and between approximately 4,600 and 9,600 per functional category across all species analyzed for each instance, depending on the number of training species [Supplementary tables 2 and 3]. For each input, we obtained the model’s output probability for each possible nucleotide identity at the central masked position. As our interest was not variant effect prediction directly, and as such we had no specific alternate allele to compare to a specific reference, we compared performance of model instances using a modified version of the GPN score which we refer to as the prediction score. The prediction score compares the average output probability of all incorrect (not observed) nucleotides with the output probability of the correct (actually observed) nucleotide. In the same way that low GPN scores highlight loci that are likely to have a strong functional impact, low prediction scores are likely to highlight loci that are particularly constrained by learnable, well-defined syntactic patterns compared to others.

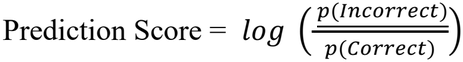

A negative prediction score indicates a higher output probability for the correct nucleotide relative to the average probability of incorrect nucleotides. In this scenario, the model assigns the correct nucleotide a probability greater than 0.25, with increasingly negative scores indicating greater confidence in the correct nucleotide. Conversely, a positive prediction score indicates a higher average output probability for incorrect nucleotides relative to the probability for the correct nucleotide. In this scenario, the model may assign moderately high probabilities to several incorrect outputs, or a particularly high probability to one specific, incorrect output. In both cases, a high prediction score suggests that any features learned during training are insufficient to predict the correct nucleotide in that context. Lastly, a prediction score of 0 indicates that the model assigns a probability of 0.25 to the correct nucleotide, equivalent to that expected by chance under a uniform distribution. The prediction score can be conceptualized as a measure of how strongly a model expects the correct nucleotide given the context. At loci with strong negative prediction scores, the surrounding context may be highly informative, either because it is conserved in the dataset or because a strong syntactical pattern within that context exists and was learned by the model.

### Model training

The original model was downloaded from the Hugging Face (Wolf et al. 2020) repository songlab/gpn-brassicales. Instances were trained on their respective datasets using a modified version of the original authors’ fine-tuning script in Python (The Python Language Reference) (version 3.12.2) (supplementary materials) with all weights unfrozen, a batch size of 6, and an initial learning rate of 0.001 with an AdamW optimizer for 4 epochs. Models were trained on an NVIDIA RTX 3090 GPU. Additional training parameters as well as the loss values at each epoch can be found in the supplementary files.

### Statistical analysis

All further analysis was carried out using the R programming language (R Core Team 2026) (version 4.5.3) and packages from the tidyverse (Wickham et al. 2019). Ridge plots were created with ggplot2 (Wickham 2016) (version 4.0.2) and the geom_density_ridges function of ggridges (Wilke 2017). Score distributions were tested for multimodality using the dip.test function from the diptest package (Mächler 2025) (version 0.77.2) with default parameters, classifying distributions as multimodal if p < 0.05. GC content was calculated as the proportion of G and C nucleotides in each input sequence. The association between GC content and localization in the UMAP embedding space was evaluated by fitting a k-nearest-neighbor regression using the less (Birbil and Cavdar 2022) package (version 0.1.0) with k = 9 and calculating the R² value using the function of the same name in the caret (Kuhn 2024) package (version 7.0.1). All code is available in the supplementary files (see Code availability).

### Genome sequence datasets

All genome assemblies and annotations were downloaded from NCBI or from JGI MycoCosm. Accessions and assembly names are available in Supplementary table 1 and in the metadata file for each model.

### Dimensionality reduction of embedding space

Embeddings were extracted from the last convolutional layer before classification, as these are generally considered to encode the most abstract features such as those relating directly to sequence function or phylogeny (West-Roberts et al. 2024). We then applied UMAP to visualize how inputs were organized in the respective embedding spaces of each instance, allowing us to examine which sequences were considered similar in terms of these abstract features and to relate them to any known sequence properties. For each model instance, we performed dimensionality reduction via UMAP on the embeddings of the test-set loci, first for start codons only and then for all functional categories together (umap package version 0.2.10 (McInnes et al. 2020)) with n_components = 2, min_dist = 0.05 and n_neighbors = 20. For reproducibility, the random seed was set to 16.

### Phylogenetic tree construction

To estimate species phylogeny, a supermatrix approach was used. Specifically, for each genome assembly, BUSCO (version 5.5.0) (Manni et al. 2021) was used with the fungi_odb10 gene set to identify conserved gene orthologs in each genome assembly. The identifiers for all complete genes were extracted, and those present in fewer than three genomes were removed. The amino acid sequences for each gene from all species were extracted and saved in individual FASTA files. For each gene, sequences were aligned using MAFFT (version 7.526; --auto) (Katoh and Standley 2013). The subsequent alignments were concatenated using PhyKIT create_concat (Steenwyk et al. 2021) to generate a supermatrix. To generate the species phylogeny, we performed 1000 ultrafast bootstrap repetitions (-bb 1000) in IQ-TREE2 (version 2.3.6) (Minh et al. 2020), using the best-fit amino acid model identified by ModelFinder (Kalyaanamoorthy et al. 2017) [Figure 1A]. The supermatrix comprised a broader set of publicly available fungal genomes. Where a species of the fine-tuning sets was not itself represented in the supermatrix, the genome of the closest available congeneric species was used as a placeholder tip.

## Results

In order to examine how well DNA language models can generalize across phylogenetic distances, we first compared the distribution of prediction scores in different functional regions using the validation data for each model instance. This data consisted of sequences from chromosomes excluded during training, but originating from seen species [Figure 1B]. Comparing prediction scores across model instances on this data allowed us to establish whether changing the phylogenetic scope of a dataset produces meaningful differences in what can be learned during training, independently of generalizability, and provided a reference point against which the prediction scores in unseen data could be interpreted.

In general, we observed very few differences in prediction score distributions within each functional category between model instances [Figure 2]. In CDS, introns, and intergenic regions, prediction scores from all models showed a unimodal distribution with means between −0.23 and −0.45 [Supplementary table 2]. Predictions were somewhat more confident in stop codons (means between −0.62 and −0.72), with all model instances producing score distributions with longer negative tails compared to the general CDS. In start codons and splice sites, we observed more variation in the average prediction score between model instances. Distributions in these functional categories were mostly multimodal (Hartigan’s dip test), with one peak near 0 and one at negative values [Supplementary table 2]. Although the Dothideomycetes instance did not produce a detectable multimodal distribution in start codons, likely due to insufficient density at the negative peak, it nevertheless followed the same pattern. Interestingly, the model instance with the lowest average prediction score was different in both cases. In start codons, the lowest average prediction score was obtained by the Ascomycota model instance (mean −3.24), whereas in splice sites it was the Pezizomycotina model instance (means of −2.71 and −3.44 in acceptor and donor sites, respectively). This result may reflect how contextual patterns become more specialized within specific phylogenetic clades for some functions, while remaining shared with more distant species for others.

**Figure 2:**
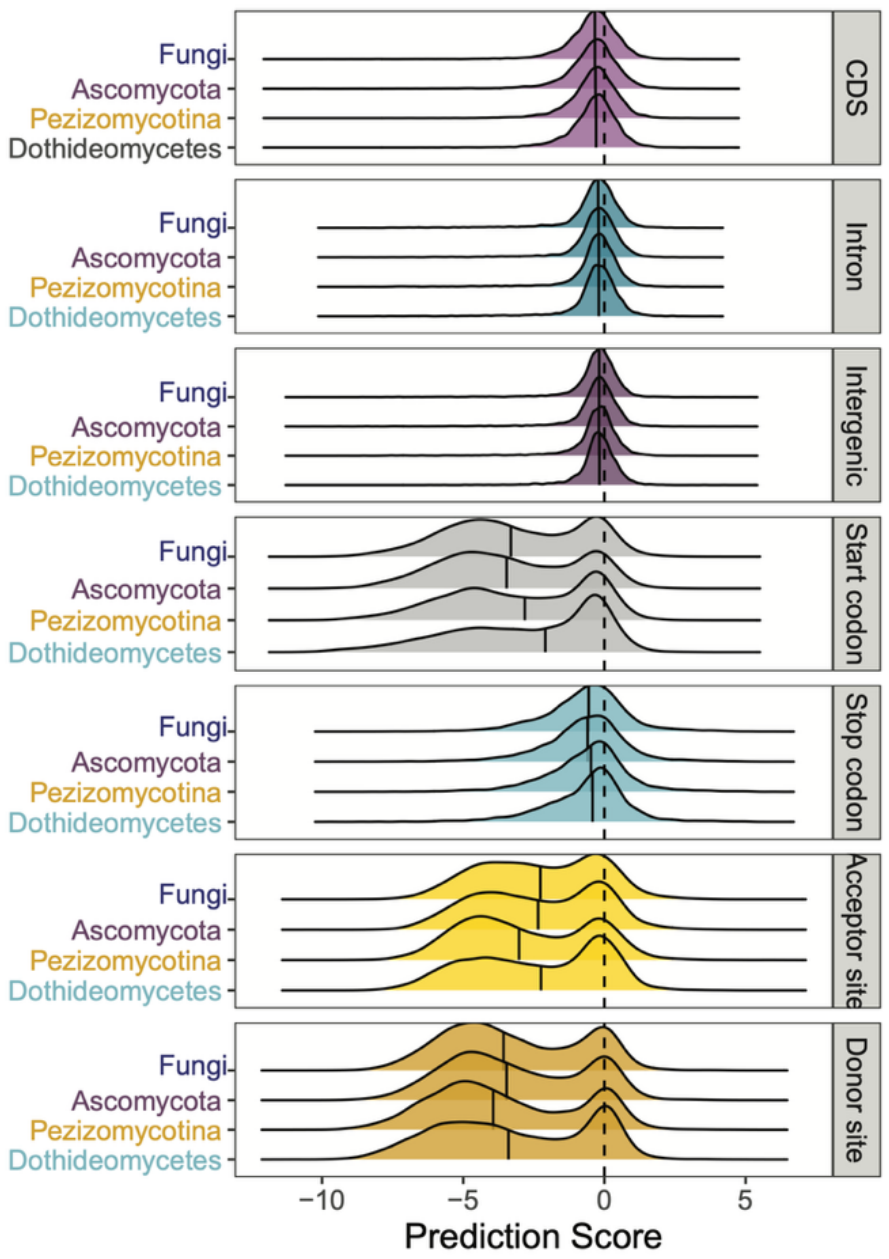
Distribution of prediction scores on the per-instance validation set (loci from chromosomes of the training species that were withheld from training) for each model instance (y-axis), by functional category of loci (panels). Untranslated regions (UTR3, UTR5) are not shown. The dashed line indicates a score of 0 and the solid vertical line within each distribution indicates its median. Negative and positive scores indicate probabilities assigned to the observed nucleotide above and below 0.25, respectively. A score of 0 corresponds to a probability of 0.25. Summary statistics are given in Supplementary table 2.

In start codons, the lower average prediction scores of the model instances trained on a wider phylogenetic scope may result from exposure to an increased diversity of sequence contexts surrounding the start of genes. This may allow the model to learn more robust features, resulting in higher confidence on the validation data. In splice sites, however, the instance with the lowest average prediction score was trained on the Pezizomycotina subphylum only. This Pezizomycotina dataset included species belonging to the Leotiomycetes, Eurotiomycetes and Sordariomycetes as well as the Dothideomycetes classes. Given that the model instance trained only on Dothideomycetes showed a similar average prediction score to the broader model instances, this result may suggest that one or more of these classes show particularly well-defined syntactic features around splice sites.

Next, we compared prediction score distributions between model instances for a common set of loci sampled from species unseen during training both within and outside each model’s respective phylogenetic range [Figure 1A]. Here, differences in prediction scores between model instances may reflect how well the syntactic features learned from each dataset apply to the sequence context in unseen species, providing insight into the potential conservation or divergence of these syntactic features across the fungal kingdom. In most cases, model instances produced very similar prediction score distributions over a common set of loci, regardless of the phylogenetic clade identity of the test species relative to the training dataset [Figure 3]. In agreement with the results of the previous section, prediction confidence across general genomic regions was almost identical between model instances for a single species, and differences between models were mostly negligible [Supplementary figure 1]. However, at loci with well-defined functions, particularly at splice sites and in start codons, prediction scores differed more strongly, both between model instances and between test species, as described below.

**Figure 3:**
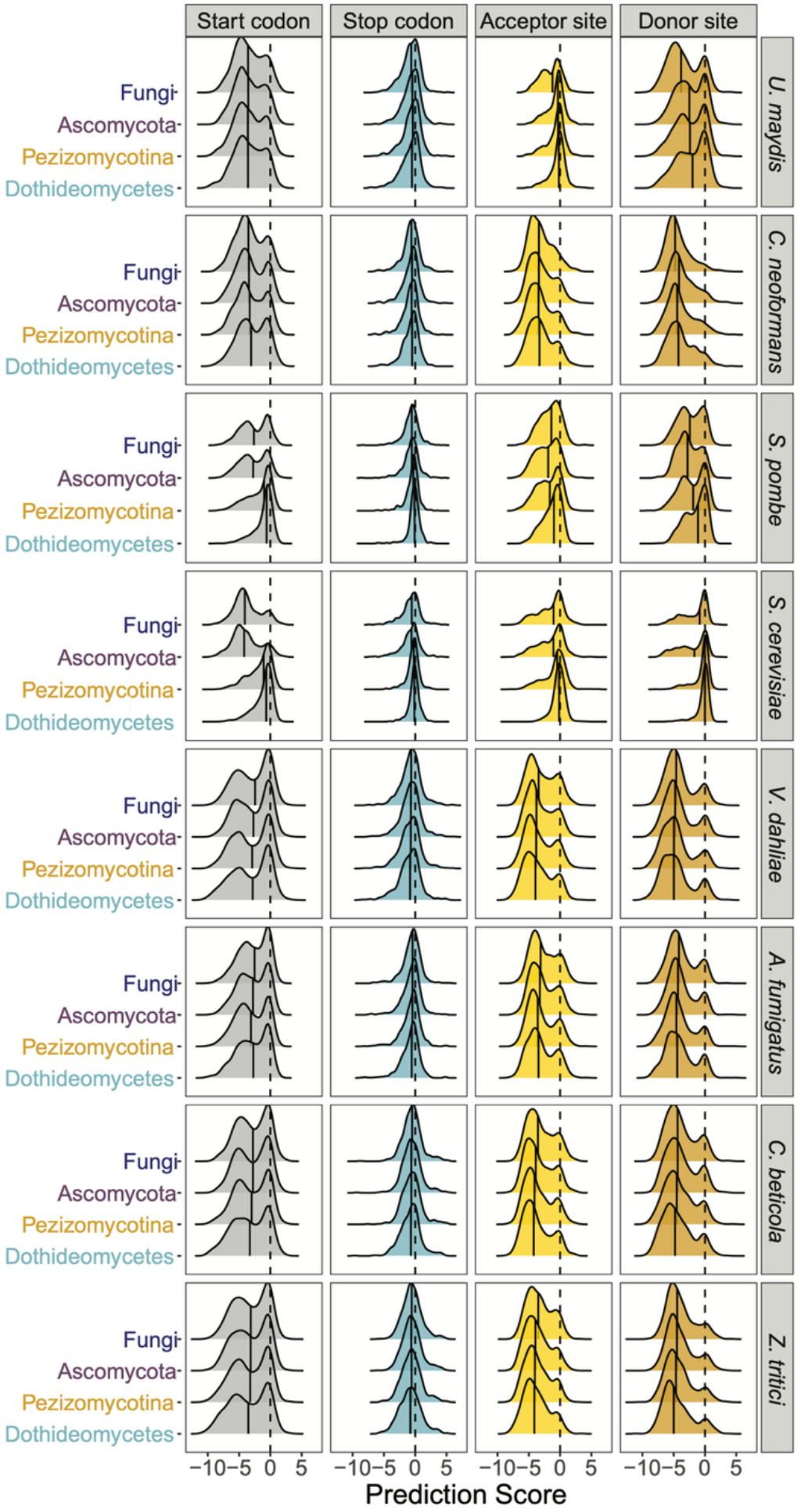
Distribution of prediction scores from each model instance (y-axis) on the shared test set for start codons, stop codons, acceptor sites and donor sites (columns) in each of the eight held-out test species (rows): *Ustilago maydis* and *Cryptococcus neoformans* (Basidiomycota), *S. pombe* and *S. cerevisiae* (Ascomycota outside Pezizomycotina), *V. dahliae* and *Aspergillus fumigatus* (Pezizomycotina outside Dothideomycetes), and *C. beticola* and *Z. tritici* (Dothideomycetes). None of the test species was seen by any model instance during training. All functional categories are shown in Supplementary figure 1. The dashed line indicates a score of 0 and the solid vertical line within each distribution indicates its median. Negative scores indicate confident, correctly predicted nucleotide identity. Positive scores indicate confident but incorrectly predicted nucleotide identity. A score of zero indicates the model assigns equal probabilities to correct and incorrect outputs. Summary statistics are given in Supplementary table 3.

The most notable difference in the average score between model instances arose in start codons in *S. cerevisiae*. Here, the median prediction score shifted from −0.66 and −1.08 for the Dothideomycetes and Pezizomycotina instances to −4.18 and −4.09 for the Ascomycota and Fungi instances [Supplementary table 3]. Only the kingdom-wide and Ascomycota instances, whose training data included 21 and 25 Saccharomycotina genomes, respectively (among them the hybrid *Saccharomyces pastorianus*, part of whose genome derives from *S. cerevisiae*), made predominantly confident predictions, whereas the score distributions of the other instances lacked a peak at strongly negative values. A similar but less pronounced pattern occurred in *S. pombe* (Taphrinomycotina) start codons, with medians of −0.59 and −1.00 for the Dothideomycetes and Pezizomycotina instances compared with −2.75 and −2.62 for the Ascomycota and Fungi instances. Notably, the training data of the latter two instances included the congeneric *Schizosaccharomyces osmophilus*. However, while the kingdom-wide and Ascomycota instances were more confident in *S. cerevisiae* than in any other test species, their performance in *S. pombe* was similar to that in other ascomycetes, with *S. pombe* start codon score distributions showing averages and peak values similar to those of the Pezizomycotina and Dothideomycetes test species (medians between −2.44 and −3.15).

The contextual features surrounding start codons in *S. cerevisiae* are particularly consistent across the genome compared to the other species investigated. Furthermore, because the instances that were not exposed to other Saccharomycotina were unable to recognize these features, they appear to be specific to this lineage. This is reinforced by the observation that all instances, including the Pezizomycotina and Dothideomycetes instances, made confident predictions in start codons of both Basidiomycota species (*Ustilago maydis* and *Cryptococcus neoformans*; medians between −3.08 and −3.60), despite neither having seen a genome from the same phylum. In fact, these two instances predicted Basidiomycota start codons with a confidence similar to that for test species belonging to the taxa seen during fine-tuning (mean scores of −2.92 to −3.42 in Basidiomycota versus −2.90 to −3.55 in Pezizomycotina and Dothideomycetes test species; Supplementary table 3), suggesting that many syntactic features surrounding start codons could be shared across the fungal kingdom. Importantly, even the narrowest instance, trained only on Dothideomycetes, did not make proportionally more confident predictions in Dothideomycetes test species than in Basidiomycota test species in a way that meaningfully altered the average prediction score (average of species means: −3.17 in the two Basidiomycota test species versus −3.43 in the two Dothideomycetes test species) [Supplementary table 4].

In addition to differences between model instances on individual species, prediction confidence in start codons and splice sites also varied more between species than in other functional categories. For example, nucleotide identity was confidently predicted in both acceptor and donor splice sites by all instances in *C. neoformans*, where all score distributions had a mean between −2.92 and −3.14 for acceptors and between −3.70 and −4.35 for donors. However, predictions were less confident in *U. maydis* acceptor sites, where mean scores ranged from −0.39 to −0.71 for the three instances trained without Basidiomycota and reached −1.47 only for the Fungi instance; in donor sites, the Fungi instance (−3.35) was also more confident than the other instances (−2.22 to −2.44). Interestingly, the Fungi model was at most marginally more confident than the other instances in *C. neoformans*, which suggests that Basidiomycota in general share features with Ascomycota in terms of context surrounding splice sites. The lower prediction scores of the kingdom-wide instance in *U. maydis* are therefore likely explained by exposure to the congeneric *Ustilago hordei* during training, suggesting that splice-site context diverged in the lineage leading to *Ustilago*. Predictions were also less confident in *S. cerevisiae* splice sites than in most other test species (mean scores of −0.21 to −1.59 in acceptor and −0.25 to −2.16 in donor sites). Unlike for start codons, exposure to other yeast genomes lowered the mean prediction score only moderately in splice sites of both *S. cerevisiae* (by 0.7 to 1.9 units, compared with 2.0 to 2.7 units in *S. cerevisiae* start codons) and *S. pombe* (by at most 1.0 unit), and most instances were more confident in *S. pombe* than in *S. cerevisiae* splice sites (e.g., Dothideomycetes instance mean acceptor scores of −1.30 versus −0.21; Supplementary table 3).

The most striking observation from the prediction score distributions was the difference in start codons for *S. cerevisiae*, where exposure to other Saccharomycotina genomes during training allowed the model to capture syntactic features that the other instances did not recognize. In order to gain further insight into what these features may be and into the apparent uniqueness of yeast start codons compared to other fungi, we investigated the structure of each instance’s embedding space through dimensionality reduction. We first performed UMAP on the embeddings from all start codon loci in the test set [Figure 4]. For all instances, three large clusters were observed. These did not correspond to the true nucleotide identity of the input sequence, which could have been expected to be a major differentiating feature between inputs given that the data was filtered to contain only start codons. Instead, clusters were well separated by nucleotide identity on the positive strand, regardless of the actual strand of the input. This was consistent across all instances [Supplementary figure 2]. Within each cluster, we observed a notable separation of *S. cerevisiae* and *S. pombe* sequences compared to all other inputs. This separation was particularly apparent for the kingdom-wide and Ascomycota instances, which was consistent with the difference in prediction score distributions observed in the previous section. Nevertheless, yeast codons tended to be located at the edge of clusters in the Pezizomycotina and Dothideomycetes instances. No other phylogenetic substructure was observed, which was consistent with the almost identical prediction confidence of all instances on the other species tested [Figure 3; Supplementary figure 1]. GC content was strongly associated with embedding space localization for every instance according to k-nearest-neighbor regression (minimum R² value of 0.757; Supplementary table 5), with *S. cerevisiae* and *S. pombe* start codons consistently occupying lower GC content regions within each cluster [Supplementary figure 3]. Because GC content and species identity are confounded in this comparison, the present analysis cannot determine whether the localization of yeast start codons reflects GC content itself or other lineage-specific sequence features.

**Figure 4:**
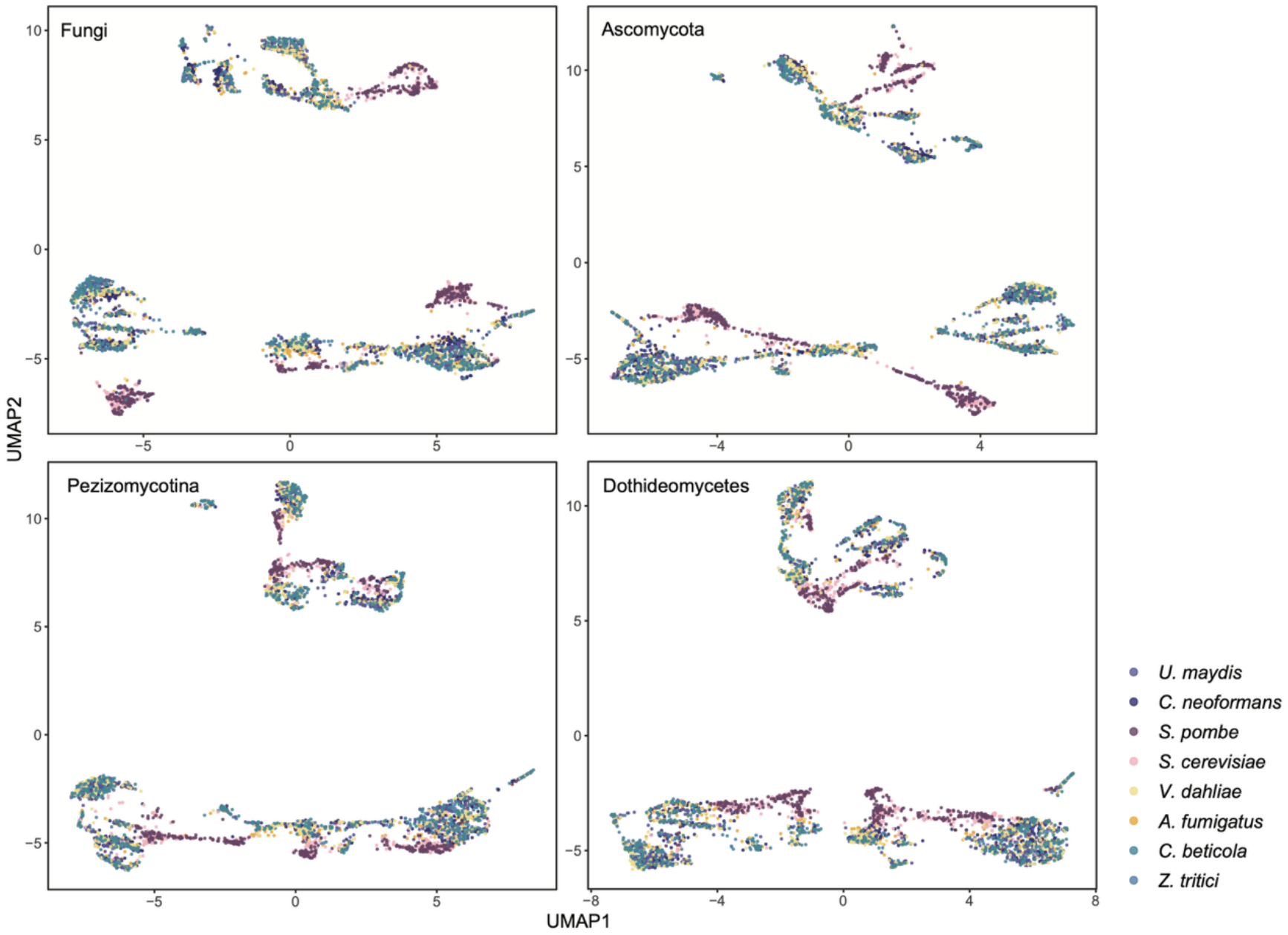
UMAP projections of last-layer model embeddings of all start-codon loci (A, T and G positions of annotated start codons) from the shared test set, colored by test species. Each panel represents an individual model instance (Fungi, Ascomycota, Pezizomycotina and Dothideomycetes). The same projections colored by positive-strand nucleotide identity and by GC content are shown in Supplementary figures 2 and 3.

Given that nucleotide identity at start codons was frequently predicted with low confidence [Figure 2], the clean separation of clusters by positive-strand nucleotide identity was surprising. This suggests that information regarding nucleotide identity is encoded in the embedding vector, but may not be the primary organizing principle when all functional contexts are considered together. In order to gain further insight, we performed UMAP on embeddings of the full set of test loci including all functional categories for each instance [Figure 5]. Because UMAP aims to preserve the local neighborhood structure of the data it is given, the organization of a projection depends on which inputs are included; structures observed among start codons alone therefore need not be preserved when all functional categories are embedded together. Here, a markedly different organization emerged. For each model instance, the full embedding space’s UMAP projection displayed multiple distinct clusters, many of which were made up of a single functional category. Some clusters corresponded to positive-strand nucleotide identity [Supplementary figure 4]. UMAPs were organized globally based on complementarity of positive-strand nucleotide pairs, with a diagonal separating A/T and G/C loci. Nevertheless, not all sequences localized to identified function-specific or identity-specific regions. For example, we observed three clusters containing start codon loci within the projected embedding space, each corresponding to a different positive-strand identity. Yet, a substantial proportion of start codons were located within the larger central clusters which contained sequences from all functional categories. Some functional categories, including stop codons and intergenic regions, were present in more than four distinct locations in the UMAPs. Sequences originating from the same species tended to be closer together within larger clusters of points [Supplementary figure 5]. In general, *S. pombe* and *S. cerevisiae* sequences were located at one edge of each cluster with inputs from *C. beticola* and *Z. tritici* sequences occupying the other. These patterns were consistent across model instances, suggesting that the phylogenetic scope of the training data did not fundamentally alter the nature of the features contained within the embedding vectors of each instance.

**Figure 5:**
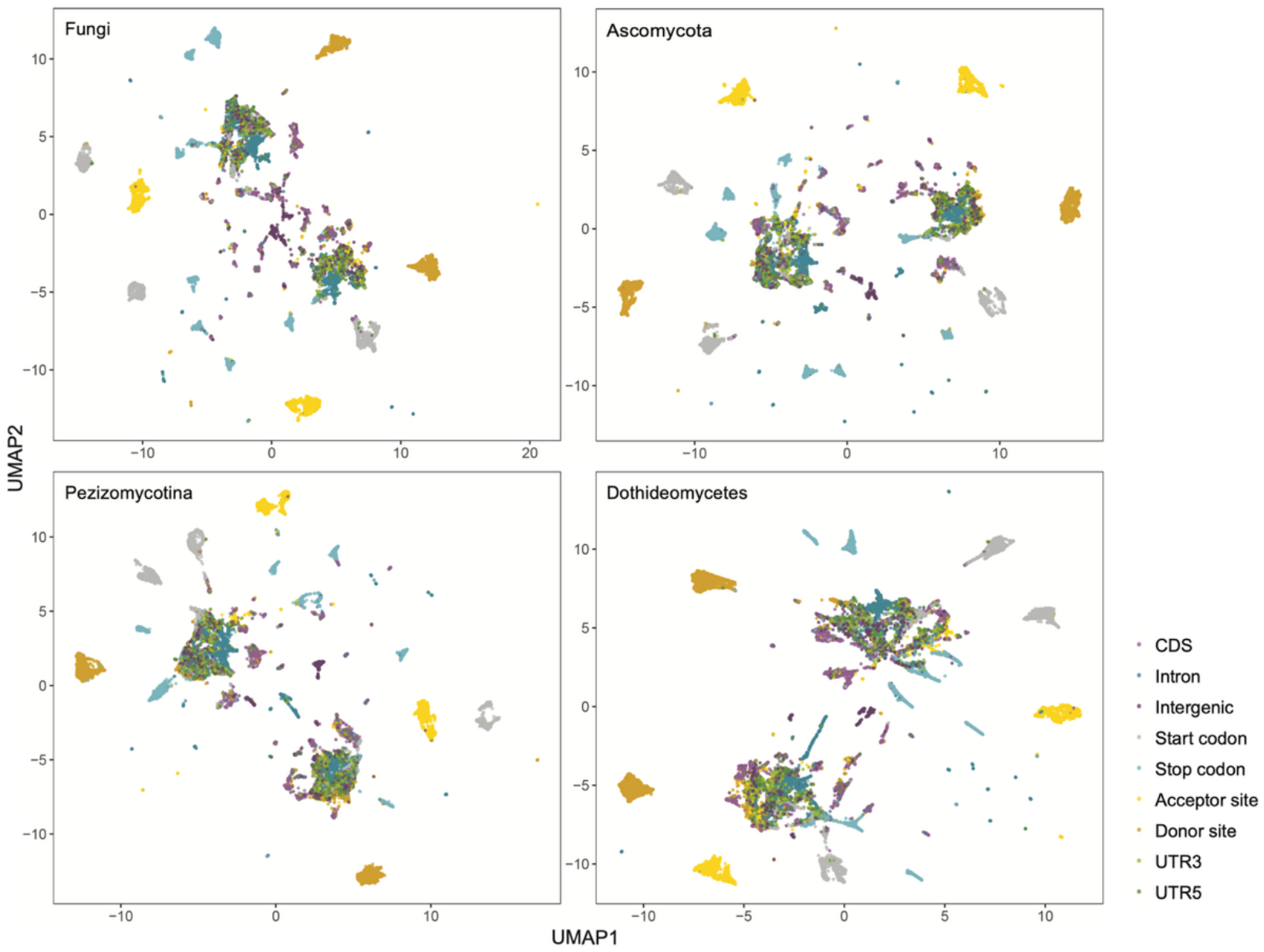
UMAP projections of last-layer model embeddings of all loci from the shared test set, colored by functional category (UTR categories are available only for the four test species with UTR annotations). Each panel represents an individual model instance (Fungi, Ascomycota, Pezizomycotina and Dothideomycetes). The same projections colored by positive-strand nucleotide identity and by test species are shown in Supplementary figures 4 and 5.

## Discussion

By fine-tuning a compact DNA language model on fungal datasets of increasing phylogenetic scope, we found that the phylogenetic scope of the training data has little effect on prediction confidence in most genomic regions, but a pronounced effect at start codons and splice sites, where the presence of closely related species in the training data influences whether learned syntactic features generalize, whereas the overall organization of the embedding spaces was similar across model instances. The resulting patterns of generalization success and failure across model instances and species reveal where syntactic features are conserved or have diverged within fungi.

The most striking result of this study was observed in start codons of two yeast species, *S. cerevisiae* and *S. pombe*, where model instances that had been exposed to other yeast genomes during training made markedly more confident predictions than the other instances. In *S. cerevisiae*, this shift coincided with the inclusion of Saccharomycotina genomes in the training data, including other *Saccharomyces* species (*S. arboricola*, *S. uvarum* and *S. pastorianus*, and additionally *S. eubayanus* in the Ascomycota dataset), which suggests that the sequence context surrounding start codons is conserved within Saccharomycotina but divergent from other Ascomycota. In *S. pombe*, which belongs to the Taphrinomycotina, the improvement coincided with the inclusion of the congeneric *S. osmophilus*, pointing to a distinct start-codon context in fission yeasts. Beyond yeasts, start codons of both Basidiomycota species were predicted with similar confidence by all instances, including those trained only on Pezizomycotina or Dothideomycetes, and exposure to Basidiomycota genomes during training did not further improve prediction confidence. This suggests that much of the sequence context surrounding start codons is shared between Basidiomycota and Ascomycota. Outside the yeasts, start-codon score distributions were often bimodal, with a subset of loci predicted with much higher confidence than the rest. The size of this subset tended to be consistent between model instances regardless of phylogenetic scope, which suggests that in most cases loci predicted with low confidence are unlikely to display consistent syntax that could be learned by exposure to more species. If these loci do display any learnable contextual features, they may be highly specific, requiring more species-specific examples in order to be recognizable. An interesting direction for future work would be to investigate how the inclusion of multiple genomes per species interacts with the overall phylogenetic scope of a training dataset.

Our observations are consistent with current knowledge about transcription initiation in yeasts. Promoter regions in budding yeasts such as *S. cerevisiae* are known to be distinct (Hahn and Young 2011; Lu and Lin 2021), in that the TSS is found 40–120 bp downstream from the TATA box, whereas in most other eukaryotes, including other fungi, it is only 30 bp. This is thought to be the result of a fundamentally different mechanism of transcription initiation in budding yeasts, known as the scanning model (Giardina and Lis 1993; Kuehner and Brow 2006; Hahn and Young 2011; Lu and Lin 2021). Recent evidence shows that the scanning model mechanism evolved after the split between *Yarrowia lipolytica* and other Saccharomycetes (Lu and Lin 2021), which is consistent with our observation that only the instances exposed to Saccharomycotina genomes were able to recognize start codon context in *S. cerevisiae*. Species-aware DNA language models trained across fungi similarly recovered the shift in transcription initiation signals associated with the scanning model (Karollus et al. 2024), indicating that this mechanism leaves a signature that models can learn from sequence alone. Beyond the initiation mechanism itself, the quantitative importance of start codon context differs across the fungal kingdom (Wallace et al. 2020), which may contribute to the differences in prediction confidence that we observe between species. Additionally, all promoters in *S. cerevisiae* appear to use the scanning model (Qiu et al. 2020; Lu and Lin 2021), which may explain the higher degree of consistency in prediction confidence in start codons compared to other species. Masking the expected positions of TATA boxes and measuring the resulting change in prediction scores would provide a direct test of whether the models rely on these features. A similar but less pronounced pattern was observed in *S. pombe*, where kingdom-wide and Ascomycota instances also showed increased prediction confidence compared to narrower instances, though to a lesser degree than in *S. cerevisiae*. While the mechanisms governing transcription initiation in *S. pombe* are less well characterized than in budding yeasts, this observation, together with the improvement associated with exposure to *S. osmophilus*, suggests that fission yeasts may also possess distinct syntactic features surrounding start codons that are not shared with other fungi.

A similarly complex picture emerged around splice sites, as our results suggest that their syntax is broadly conserved across the fungal kingdom, including between Basidiomycota and Ascomycota. This is highlighted by the confident predictions made by the narrowest model on *C. neoformans*, which did not access direct representation of a Basidiomycota genome during training. However, conservation was not universal across all species. In *U. maydis*, the model instance trained on the widest phylogenetic scope was markedly more confident than the other instances at splice sites, particularly at acceptor sites, likely due to exposure to the congeneric *U. hordei*. This suggests that splice-site syntax diverged in the lineage leading to *Ustilago*; denser sampling of Ustilaginomycotina would be required to determine at which taxonomic level this divergence occurred. We also observed low prediction confidence for yeast splice sites, though, in contrast both to *Ustilago* and to start codons in the same species, exposure to other yeast genomes only moderately improves prediction confidence. This may indicate that context at splice sites in yeasts is either not consistent enough to learn from limited examples, or so divergent that exposure to other syntactic dialects completely inhibits the model from learning a generalizable pattern in such genomes. Conversely, on the validation data, the instance trained on Pezizomycotina reached the lowest average prediction scores at splice sites, suggesting that one or more of the Leotiomycetes, Eurotiomycetes or Sordariomycetes display particularly well-defined syntactic features around splice sites. Identifying the class(es) responsible would require additional training on each of these groups individually, which represents an interesting direction for future investigation using a similar approach.

As for start codons, our results echo current knowledge about variation in splicing in different fungi. A comparison of introns between several fungal species revealed that both *U. maydis* and *S. cerevisiae* had comparatively fewer but longer introns than other fungal species, including *C. neoformans* and *S. pombe* (Kupfer et al. 2004; Ho et al. 2007). Additionally, both species lack major components of the RNAi machinery (Feldbrügge et al. 2008). These differences may explain the lower prediction confidence at splice sites in both species. Despite these shared features, the shapes of the prediction score distributions differ between the two species, which suggests that many splice-site-associated syntactic features are not shared between *S. cerevisiae* and *U. maydis*. Consistently, introns in *S. cerevisiae* are on average 1.5 times as long as in *U. maydis* (Ho et al. 2007). *U. maydis* also has more conserved orthologs of the human exon junction complex (Feldbrügge et al. 2008). This supports the idea that both species may have evolved elements of their splicing mechanisms independently. In conjunction, our study reveals that the conservation of syntactic features can vary considerably between different types of functional loci and across species. Phylogenetic distance alone is a poor predictor of such feature differentiation across a kingdom. In some cases, syntactic and regulatory features may be erroneously assumed to be conserved across fungi. The comparative approach presented here helps identify idiosyncrasies shared among narrow clades. By comparing model instances trained on different phylogenetic scopes and testing on representative species per clade, it is possible to narrow syntactic divergence to specific groups, rather than attributing it either to individual species or broader taxa, as is demonstrated by the contrast between *U. maydis* and *C. neoformans* splice sites, allowing us to localize divergence to the lineage leading to *Ustilago*. We also observed marked differences in model prediction confidence between functional regions that did not depend on the model’s training data or on the species tested. In these cases, such as for stop codons, one likely explanation is that the 512-bp context was not enough to capture any reliable, defining features. An interesting direction for future work would be to investigate how the range in which syntactic features are found influences patterns of conservation between species.

The embedding spaces provided a complementary view of what the models learned. In all instances, start-codon embeddings were organized primarily by the identity of the masked nucleotide on the positive strand rather than on the coding strand, and GC content was strongly associated with their position in the embedding space. Yeast start codons, which have lower GC content, occupied distinct regions within these clusters, most clearly in the instances that had been exposed to other yeast genomes. When all functional categories were embedded together, the overall organization was likewise similar across instances, combining function-specific clusters with large clusters that mixed loci from all categories. Together, these observations suggest that the embedding spaces largely reflect sequence properties shared across fungi, such as base composition and positive-strand nucleotide identity, and that phylogenetic scope modulates which lineage-specific features are captured within this common structure rather than restructuring it.

Several limitations should be considered when interpreting these results. First, we used a single, compact convolutional architecture with a fixed 512-bp context; larger models or longer contexts may capture features that GPN does not. Second, each dataset contained a single genome per species, and the representation of lineages was uneven owing to data availability; in particular, Saccharomycotina accounted for 25 of the 40 genomes of the Ascomycota dataset and 21 of the 41 genomes of the Fungi dataset. Third, the training data of the Ascomycota and Fungi instances included the interspecific hybrid *S. pastorianus*, part of whose genome derives from *S. cerevisiae*, so that these instances were not entirely naive to *S. cerevisiae* sequence. Finally, gene annotations were obtained from different sources and may differ in quality, which could affect the functional labels of individual loci.

Our findings have direct implications for the use of DNA language models as variant effect predictors. Importantly, our results suggest that a wider phylogenetic scope does not universally improve predictive power. This is consistent with a fungal language model that reached its lowest validation loss with an order-level rather than a kingdom-wide training set (Chao et al. 2025), and extends that observation by showing that the scope required depends on both the functional region and the lineage considered. Critical factors include whether the training data covers representatives of the lineage of interest, particularly in functionally constrained regions. This is supported by the observation that training data did not fundamentally alter the nature of the features encoded in the embedding space, but rather influenced which lineage-specific syntactic features were captured. As the output probabilities of DNA language models are directly used to estimate variant effects in most existing approaches (Meier et al. 2021; Benegas et al. 2023; Brandes et al. 2023; Benegas et al. 2025), training on a dataset that lacks representation of the target lineage may introduce systematic bias in predictions at functionally critical loci. Assessing *a priori* what functional regions and lineages are most susceptible to this bias is non-trivial, and represents an important consideration for the application of DNA language models to variant effect prediction in non-model organisms, one of the main promises of these emerging techniques. We suggest that this be a central focus of future work in order to ensure that tools derived from DNA language models are as generalizable and therefore as useful as possible.

## Data availability

All genome assemblies and annotations used in this study are publicly available from NCBI and JGI MycoCosm; accessions are listed in Supplementary table 1. Training files are available from Zenodo (https://doi.org/10.5281/zenodo.25566923).

## Code availability

All code used for data preparation, model fine-tuning and analysis is available from Zenodo (https://doi.org/10.5281/zenodo.25566923).

## Acknowledgments

We are grateful for helpful feedback from Théophile Sanchez and Samuel Horsfield on an earlier version of this manuscript.

## Author contributions

Conceptualization: HG, AF, DC; data curation, formal analysis, methodology: HG, AF, TB; investigation, software, visualization, writing – original draft: HG; writing – review & editing: HG, DC; supervision: DC

