## Supplementary Figures for "How phylogeny shapes what a DNA language model learns about coding sequence syntax in fungi"

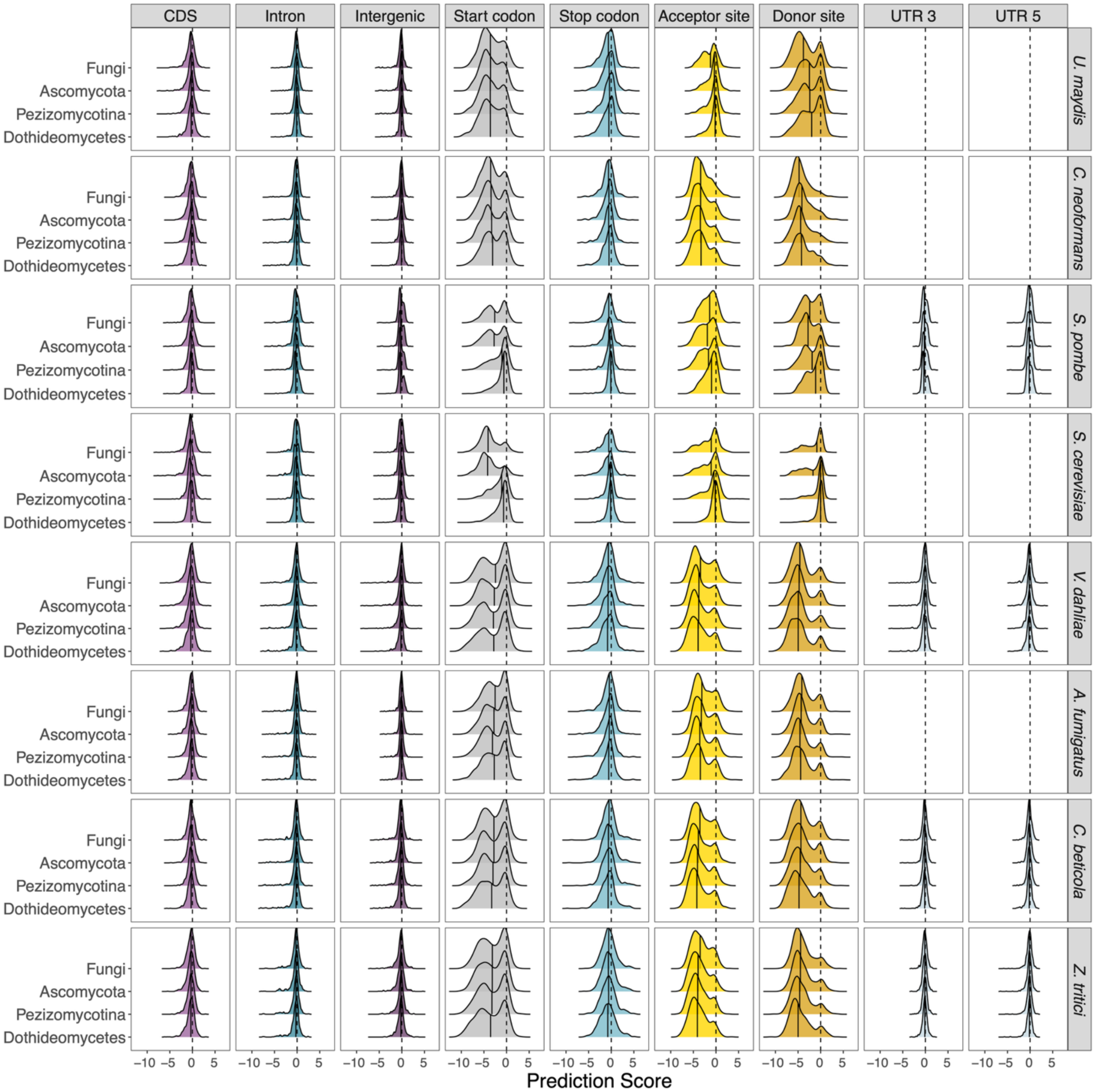


**Supplementary figure 1:** Distribution of prediction scores from each model instance (y-axis) on the shared test set for all functional categories of loci (columns) in each of the eight held-out test species (rows). The dashed line indicates a score of 0 and the solid vertical line within each distribution indicates its median. Negative scores indicate confident, correctly predicted nucleotide identity. Positive scores indicate confident but incorrectly predicted nucleotide identity. A score of zero indicates the model assigns equal probabilities to correct and incorrect outputs. UTR annotations were not available for *U. maydis*, *C. neoformans*, *S. cerevisiae* and *A. fumigatus*.

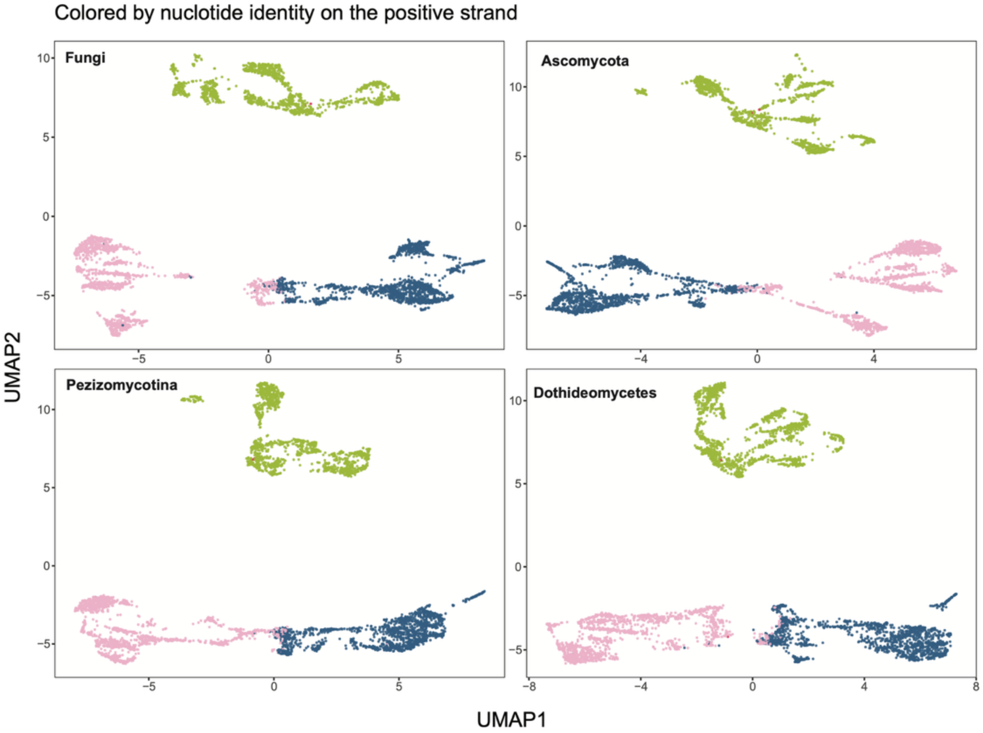



**Supplementary figure 2:** UMAPs of last-layer model embeddings of all start-codon loci from the shared test set, colored by nucleotide identity on the positive strand (regardless of the strand of the input sequence). Each panel represents an individual model instance.

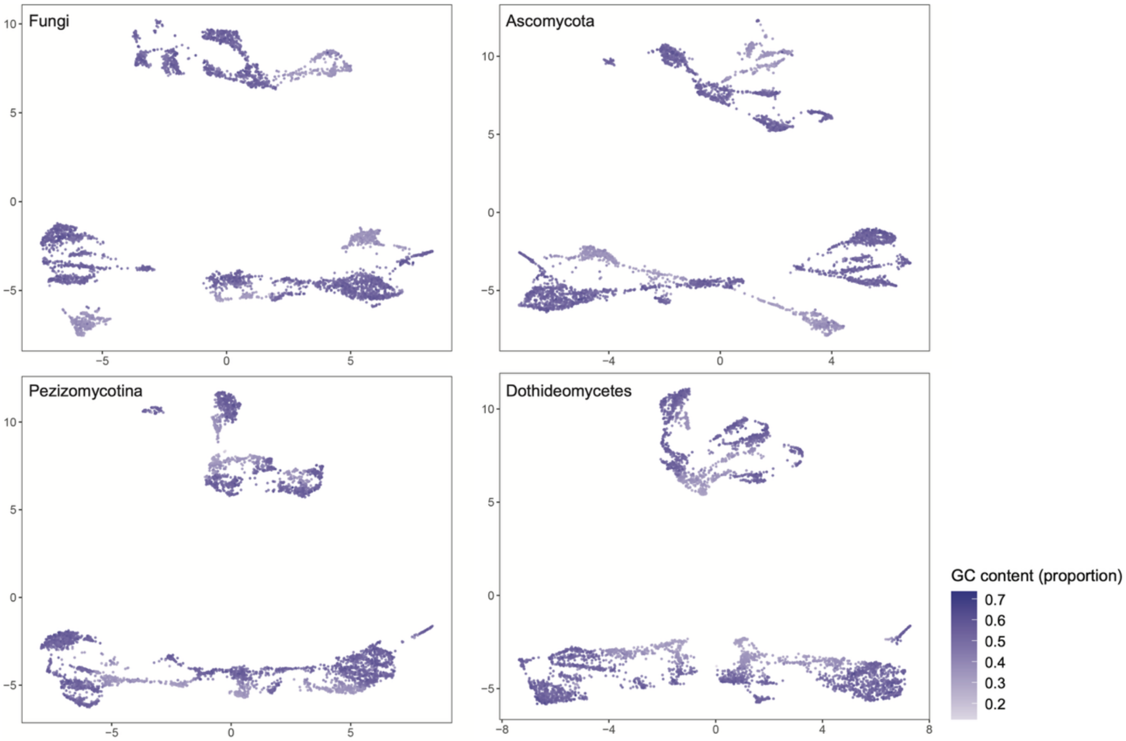


**Supplementary figure 3:** UMAPs of last-layer model embeddings of all start-codon loci from the shared test set, colored by GC content of the input sequence. Each panel represents an individual model instance. $R^2$ values for the association between GC content and position in the UMAP are given in Supplementary table 5.

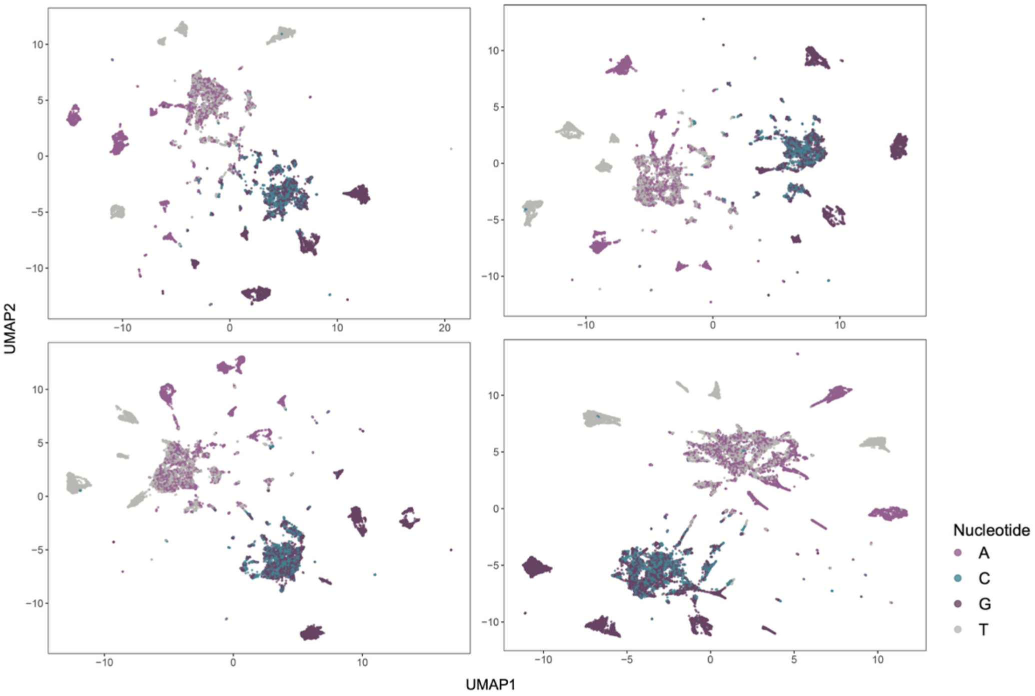


**Supplementary figure 4:** UMAPs of last-layer model embeddings of all loci from all functional categories in the shared test set, colored by nucleotide identity on the positive strand (regardless of the strand of the input sequence). Each panel represents an individual model instance: Fungi (top left), Ascomycota (top right), Pezizomycotina (bottom left) and Dothideomycetes (bottom right).

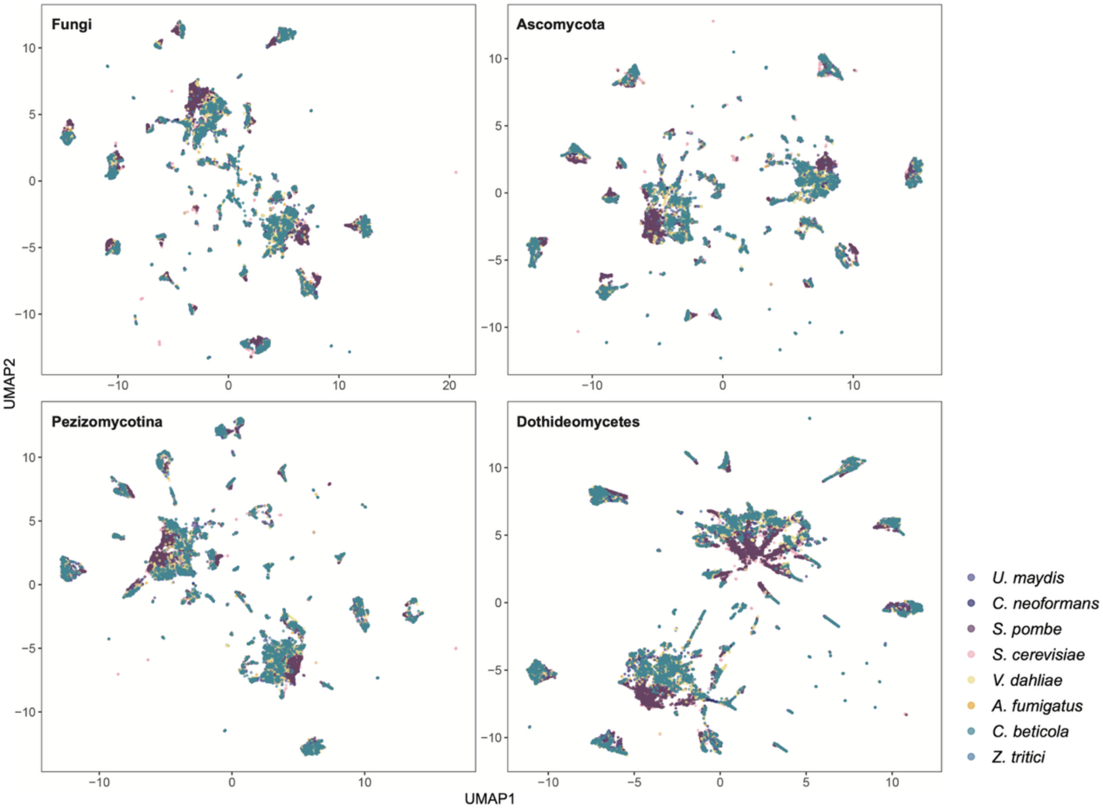



**Supplementary figure 5:** UMAPs of last-layer model embeddings of all loci from all functional categories in the shared test set, colored by test species. Each panel represents an individual model instance.
